# Comparing the impact of “community-based” and “top-down” tsetse control using Tiny Targets in small-scale field trials in the Democratic Republic of Congo

**DOI:** 10.64898/2026.11.26.769480

**Authors:** Calmes Bouaka, Rob Sunnucks, Fabrice Mpembele, Catiane Vander Kelen, Paul R Bessell, Sophie Dunkley, Andrew Hope, Emma L Davis, Kat S Rock, Inaki Tirados

## Abstract

*Gambiense* human African trypanosomiasis (gHAT) elimination in the Democratic Republic of Congo (DRC) requires a paradigm shift. Large-scale, expert-led vector control programmes cannot be expanded to all endemic foci, particularly in remote areas with limited resources and declining international funding. Community-based vector control could provide a complementary strategy to decentralise vector control and extend interventions beyond the operational reach of national programmes. This study compared the effectiveness of top-down and community-based vector control interventions using Tiny Targets in reducing tsetse densities in two endemic clusters in DRC. The top-down approach targets tsetse habitats along major rivers, whereas community-based deployment focuses on habitats closer to where people are active, including fishponds, small streams and agricultural areas. A 15-month field trial was conducted across six villages, randomly allocated to one of three arms: (i) no intervention; (ii) top-down, expert-led intervention; or (iii) an intervention targeting community-identified habitats, implemented by experts. Tiny Targets were deployed twice a year with quarterly entomological monitoring. Tsetse catches, expressed as apparent density per trap per day (ADT), and reductions relative to the baseline were analysed using generalised linear models (GLMs). The best-fitting model was selected using the corrected Akaike Information Criterion (AICc). At baseline (T0), 155 tsetse flies were captured (overall mean catch 0.24 flies/trap/day, 95% CI [0.207, 0.285]), with the highest densities in top-down areas (0.53, 95% CI [0.428, 0.639]). GLMs showed significant differences in tsetse density changes among arms. Top-down interventions achieved the fastest and greatest reductions, with a mean reduction of 92.2% (95% CI: [84.7, 96.0]). Importantly, community-based deployment also achieved significant and sustained suppression, with a mean reduction of 89.5% (95% CI: [77.2, 95.1]), demonstrating its entomological impact. These findings support the integration of community-based vector control into gHAT elimination strategies in DRC, particularly in remote or resource-limited pre-elimination settings.

**Author summary:** There have been substantial declines in the number of sleeping sickness cases in the Democratic Republic of Congo (DRC), but additional efforts are needed to achieve elimination. The disease is transmitted by tsetse flies, and reducing their populations using Tiny Targets has been shown to be effective to control the disease in the country. However, large-scale tsetse control programmes led by experts are difficult to expand and sustain, particularly in remote areas with limited resources. Involving local communities could provide a complementary approach to controlling tsetse flies. We conducted a 15-month study across six villages in DRC to compare two approaches to tsetse control using Tiny Targets. In the conventional approach, experts deployed targets along major rivers where tsetse flies are commonly found. In the community-based approach, local communities identified areas where people frequently encounter tsetse flies, such as fishponds, small streams and agricultural fields, where targets were subsequently deployed by experts. We found that both approaches substantially reduced tsetse populations, with reductions of 92.2% and 89.5% in the conventional and community-based approaches, respectively. Our findings suggest that community-based approaches could complement conventional tsetse control programmes and support sleeping sickness elimination in remote and resource-limited areas.

## 1. Introduction

Human African trypanosomiasis (HAT), or sleeping sickness, is a fatal neglected tropical disease (NTD) that occurs in rural and poor-resource regions of Africa. The disease is caused by protozoan parasites of the genus *Trypanosoma*, transmitted to humans through the bite of infected tsetse flies (*Glossina* spp.). The disease occurs in two forms: (i) the Gambian form (gHAT), caused by *T. b. gambiense* and characterised by slow progression in West and Central Africa, and (ii) the Rhodesian form (rHAT), caused by *T. b. rhodesiense*, which progresses more acutely and occurs in East and Southern Africa (Kennedy, 2013; Büscher et al., 2017).

The most recent major HAT epidemics peaked in the 1990s, when more than 35,000 cases were reported annually between 1997 and 1998 (WHO, 1998; Headrick, 2014). Sustained efforts since 2000 by the World Health Organization (WHO), national sleeping sickness control programmes (NSSCPs), and other partners reduced the number of reported cases to a historic low, falling below 10,000 per year for the first time in 2009 (Simarro et al., 2011). Therefore, in 2012, WHO launched a roadmap targeting the elimination of gHAT as a public health problem by 2020, defined as less than 1 new case per 10,000 population at risk in at least 90% of foci and the interruption of transmission by 2030 (Holmes, 2014; Simarro et al., 2015). Since then, global annual cases of gHAT have continued to decline steadily, from 2,110 new cases reported in 2016 (Kennedy, 2019), to 953 in 2018 (Franco et al., 2018) and 799 in 2022 (Franco et al., 2024). The global elimination as a public health problem target was reached in 2022 (Franco et al., 2024).

The Democratic Republic of Congo (DRC) has been the country most affected by gHAT. Of the 444,253 cases reported globally between 1990 and 2024, 68.5% originated in the DRC (WHO Global Health Observatory Data). Despite substantial progress in disease control, with reported cases declining from a high of 26,318 in 1998 to 330 in 2024, the DRC remains the country most affected by gHAT, accounting for 61.8% of all cases reported worldwide during 2020–2024 (Franco et al., 2024). As the country moves towards elimination, further reductions in transmission are likely to become increasingly difficult to achieve. This is a common challenge in the final stages of infectious disease elimination, when residual transmission becomes increasingly focal, heterogeneous, and difficult to detect and interrupt (Ortu & Williams, 2017). For vector-borne diseases such as gHAT, interactions among hosts, vectors, and parasites add further spatial and temporal complexity to transmission dynamics (Stone & Chitnis, 2015). Consequently, reducing already very low annual case numbers to zero requires programmes to identify and interrupt residual transmission despite constraints on surveillance, access, funding, and potential disruption of control activities by conflict, population displacement, and other health and social emergencies.

For decades, gHAT control has relied primarily on active case detection and treatment. These medical interventions have contributed substantially to the decline in disease burden, but active screening rarely reaches more than 75% of the population at risk (Solano et al., 2013). Moreover, some infected individuals may remain undetected because of limitations in diagnostic sensitivity (Checchi et al., 2011). In the absence of a vaccine or prophylactic drugs (Lumbala et al., 2018), reducing contact between humans and infected tsetse therefore provides a complementary means of interrupting transmission. The development of insecticide-treated “Tiny Targets” provided a simple and cost-effective approach to vector control (Shaw et al., 2015; Rayaisse et al., 2020; Courtin et al., 2022). Tiny Targets are small blue-and-black insecticide-treated panels designed to attract and kill tsetse. Field studies have demonstrated that they can substantially reduce tsetse densities (Solano et al., 2013; Courtin et al., 2015; Vale et al., 2015), while their simplicity and relatively low cost make them suitable for large-scale deployment (Shaw et al., 2013). Modelling and field evidence further indicate that vector control can act synergistically with screening and treatment to accelerate reductions in gHAT transmission (Rock et al., 2015, 2017). Tiny Targets have consequently been incorporated into elimination activities in several gHAT-endemic countries, including Uganda, Guinea, Côte d’Ivoire, Chad, Cameroon, Angola, South Soudan and the DRC (Shaw et al., 2015; Courtin et al., 2015; Mahamat et al., 2017; Ndung’u et al., 2020; Tirados et al., 2020; Tresor et al., 2023). Furthermore, gHAT screening imposes a very high financial burden on those who present for testing (Snijders et al., 2026). As the disease nears elimination, this burden must be reduced, and shifting the focus towards vector control offers an opportunity to do so.

Large-scale deployment of Tiny Targets began in the DRC in 2014 (Tirados et al., 2020), prioritising areas where modelling predicted that combining vector control with screening and treatment would accelerate progress towards elimination (Rock et al., 2015, 2017; Huang et al., 2022). Deployment has largely followed an expert-led, “top-down” model, in which trained teams travel by traditional dugout canoe along major rivers to install targets on the riverbanks (Tirados et al., 2015). This approach has been shown to reduce tsetse populations and to contribute to reducing transmission (Bessell et al., 2021). However, sustaining intensive expert-led operations across the DRC presents substantial logistical and financial challenges. The country’s size, poor transport infrastructure, and limited human and financial resources restrict the areas that centralised teams can routinely reach. These constraints become particularly important as transmission becomes more focal and programmes must sustain control in dispersed or hard-to-reach locations, despite declining case numbers and shrinking global health funding.

The transition towards elimination therefore calls for more flexible, directed approaches that can complement large-scale national vector control operations. Rather than replacing expert-led deployment, decentralised approaches could extend vector control to locations that national teams cannot access or cannot visit frequently enough to maintain effective coverage. This may be critical for residual transmission hotspots associated with small streams, agricultural areas, fishponds, and other sites of frequent human–tsetse contact, which teams working along major rivers rarely reach. Although large-scale Tiny Target interventions have shown clear entomological and epidemiological benefits (Ndung’u et al., 2020; Tirados et al., 2020; Bessell et al., 2021; Tresor et al., 2023), the impact of smaller, locally implemented interventions on tsetse populations remains uncertain.

Community-based deployment of Tiny Targets represents one potential approach to achieving such decentralisation. The simplicity of the technology allows local community members to be trained to deploy and maintain targets, potentially reducing reliance on specialised teams while extending the geographical reach of vector control. Evidence from Uganda indicates that community-led deployment of Tiny Targets is feasible and well accepted (Kovacic et al., 2015), while pilot activities in the DRC have demonstrated strong community motivation and active participation (Vander Kelen et al., 2023). Community members have detailed knowledge of their local environment and routinely visit locations associated with livelihoods and daily activities, including farmland, fishponds, and small streams. Community-led deployment could therefore extend vector control to potential transmission sites that specialised teams find difficult to reach or rarely visit. Decentralising deployment could also facilitate more focused intervention in residual transmission hotspots, reduce some of the logistical challenges, and strengthen local ownership of elimination activities.

Despite encouraging evidence regarding the feasibility and acceptability of community participation in Tiny Targets deployment (Kovacic et al., 2015; Vander Kelen et al., 2020), no study has yet quantified the impact of this approach on tsetse populations. Establishing whether decentralised deployment can achieve measurable vector suppression is an important step in determining whether this approach could complement existing national control activities. This study therefore compares the impact of community-led and expert-led (“top-down”) Tiny Targets deployment on tsetse population density in the DRC. It provides preliminary evidence on the potential role of decentralised vector control as a sustainable and scalable component of the ‘last mile’ of the WHO roadmap towards gHAT elimination in the DRC.

## 2. Methods

### 2.1. Ethics statement

The research protocol was approved by the ethical committees of the Institute of Tropical Medicine in Antwerp, Belgium (ref: 1157/17) and the public health school of the University of Kinshasa, DRC (ref: ESP/CE/029/2017). Prior to data collection the authorities of Kengue and Idiofa health zones and village chiefs were informed about the objective of the research. All participants in vector control activities were informed about the objective of the research, their voluntary participation and their right to withdraw from the study. For this study, no data were recorded or collected from the participants.

### 2.2. Study design

To evaluate and compare the impact of community-based versus top-down vector control strategies on tsetse density, we conducted a 15-month field trial starting in July 2024. It had three intervention arms in each of the two clusters, one in Kwilu province and one in Kwango province. Villages were eligible if they were located within 2.5 km of a river and had reported at least one gHAT case between 2018 and 2022. Where possible, they were also isolated from other settlements within a 4 km radius. Each cluster comprised:

i. a **top-down intervention area**, where Tiny Targets were deployed along the main river by expert teams (Fig. 1A); and
ii. a **community-based intervention area**, where targets were deployed at key human–tsetse contact points identified by local communities and installed by expert teams in collaboration with community members (Fig. 1B).
iii. a **non-intervention area**, where no vector control was implemented (Fig. 1C);

**Fig. 1.**
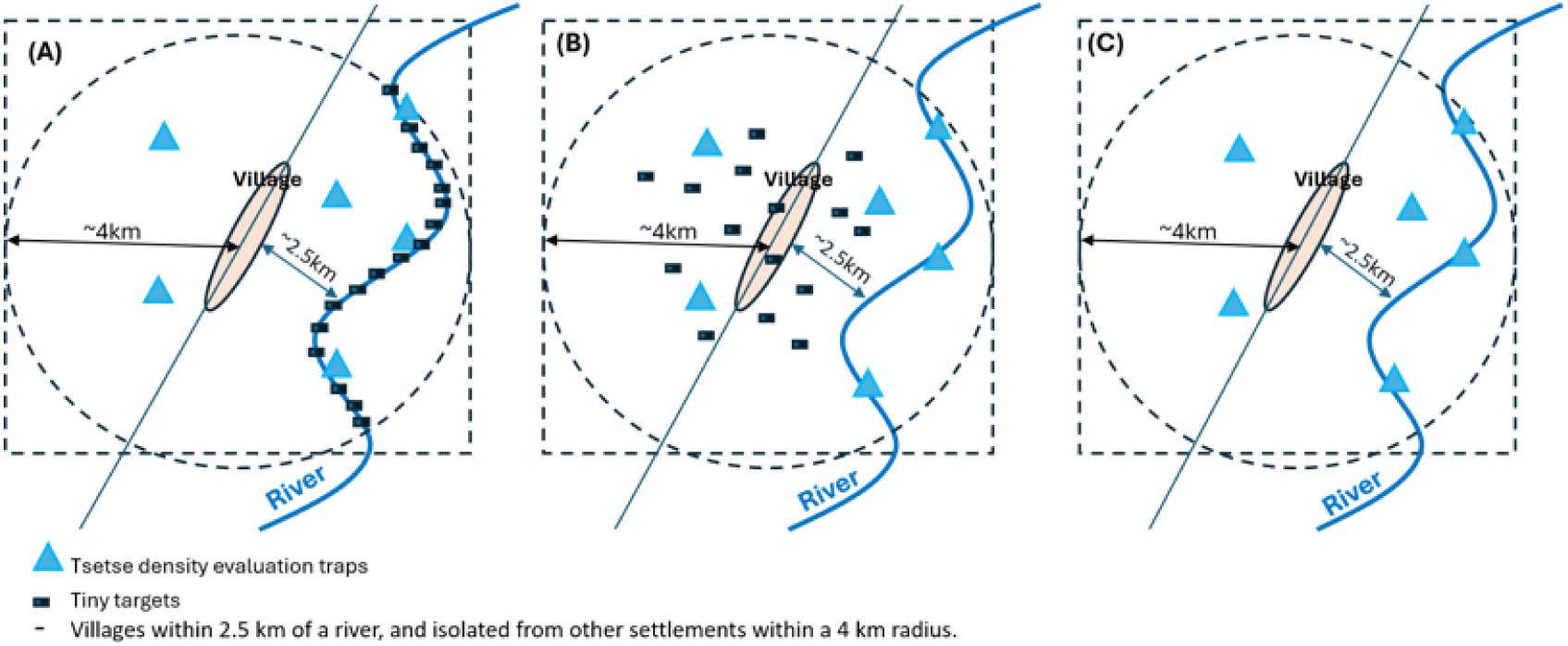
Conceptual diagram of the different study arms. (A) Top-down intervention: Tiny Targets deployed along the main river. (B) Community-based intervention: Tiny Targets deployed near fields, fishponds and streams used by the local community. (C) Non-intervention: no vector control.

Tiny Targets were deployed twice a year at the start of the long (May–August) and short (December–February) dry seasons. The impact of the interventions was evaluated through quarterly entomological surveys. In all three arms, entomological monitoring was conducted by expert teams, both along the rivers and at the main human–tsetse contact points identified by local communities.

### 2.3. Study areas

Following the inclusion criteria, six villages were selected: three in Kenge health zone, Kwango province (Cluster 1: Gabia, Kasau Nzadi, and Kuka Chef), and three in Idiofa health zone, Kwilu province (Cluster 2: Dismosi, Mbwem, and Nsina Kwilu) (Fig. 2).

**Fig. 2.**
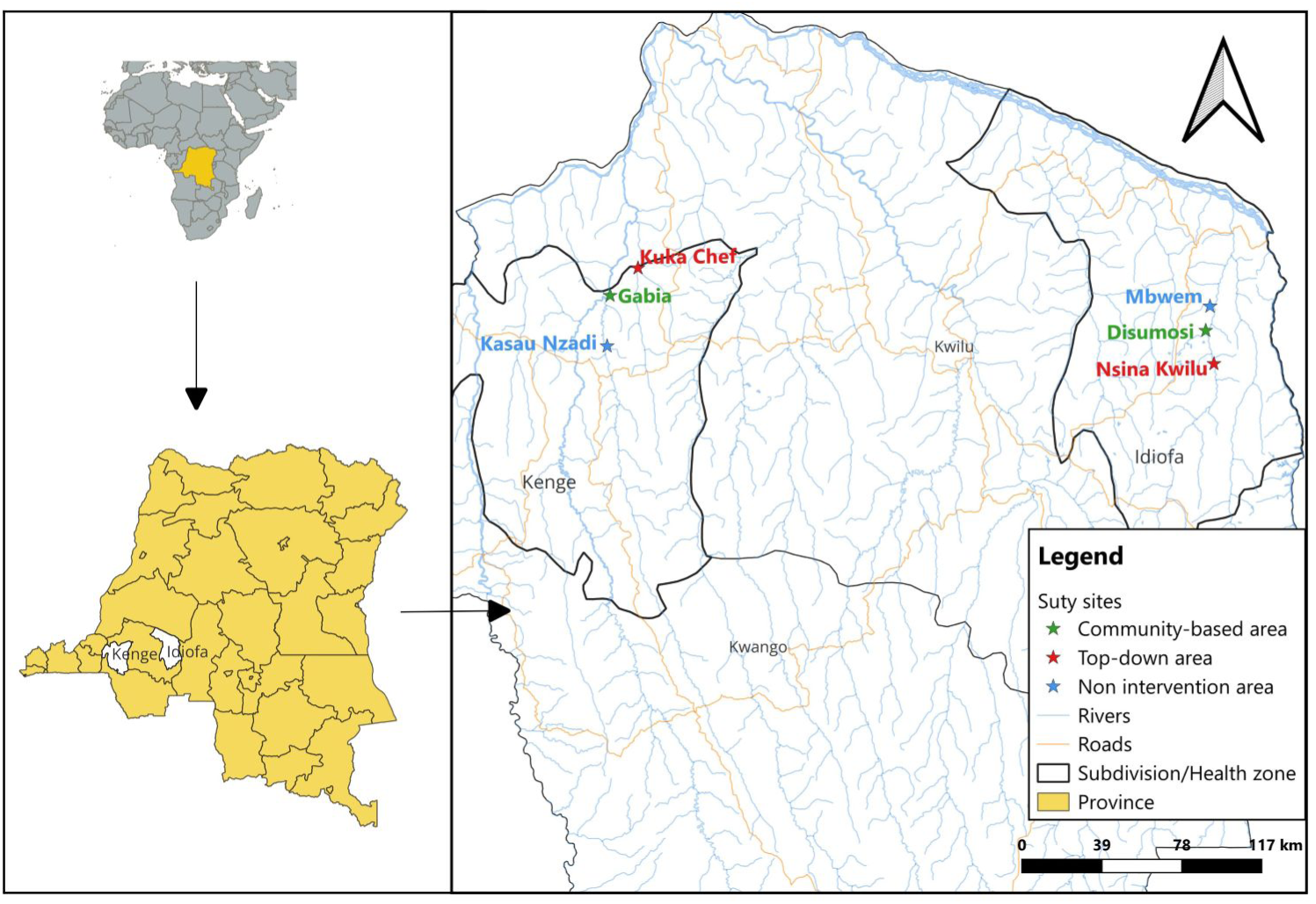
Map of the study villages in each intervention arm. Map designed using GADM shapefiles (https://gadm.org/download_country.html)

Kenge (Lat: 4.805° S, 17.041° E) is the capital city of Kwango Province, with an estimated 2018 population of 306,488 inhabitants distributed over an area of 5,558 km² (Etshumba et al., 2024). The area has a dense hydrographic network formed by four major rivers, namely Wamba, Inzia, Gobari, and Boko (Etshumba et al., 2024). Idiofa is a town in Kwilu province (4.966° S, 19.591° E), with an estimated population of 61,056 in 2012 (World Gazetteer, 2012). The Loange river forms the eastern boundary of Idiofa territory, and other rivers, including the Lubue and Pio Pio, also cross the area. The climate of the study area is marked by seasonal variation in rainfall, with a long rainy season extending approximately from September to mid-May and a main dry season from mid-May to August. The rainy season is typically interrupted by a short period of reduced rainfall between January and February, commonly referred to as the short dry season. The landscape of both health zones is predominantly rural, with varied topography that includes high plateaus and rolling hills. The main livelihoods are farming, livestock rearing, and fishing.

Within each cluster, villages were randomly allocated to the three study arms: Kuka Chef and Nsina Kwilu to the top-down intervention, Gabia and Dismosi to the community-based intervention, and Kasau Nzadi and Mbwem to the non-intervention arm.

### 2.4. Community sensitisation and training

Prior to the intervention, community sensitisation was conducted in Mai 2024 in all study villages to inform local populations about tsetse, gHAT transmission, the role of Tiny Targets, and the planned vector control activities. In addition, each village – regardless of study arm – set up a vector control group of 12 people (men and women), who received practical training in tsetse identification, basic entomological surveys, and vector control implementation. Following the training, each group produced a participatory map of their villages, identifying the distribution of agricultural fields, fishponds, forests, small streams, and other locations they considered suitable tsetse habitats, or where they frequently experienced tsetse bites (Fig.3). These maps were subsequently used to identify key human–tsetse contact sites for entomological surveys and to guide the deployment of Tiny Targets. In the top-down arm, entomological surveys and Tiny Targets deployment were led by the NSSCP central team, supervised by an expert from the Liverpool School of Tropical Medicine (LSTM). In the community-based arm, an adapted version of the methodology described by Vander Kelen et al. (2020) was used. To minimise differences in deployment effort between villages, the deployment of Tiny Targets was led by expert teams of the NSSCP, working with the local vector control group (Fig.3).

**Fig. 3.**
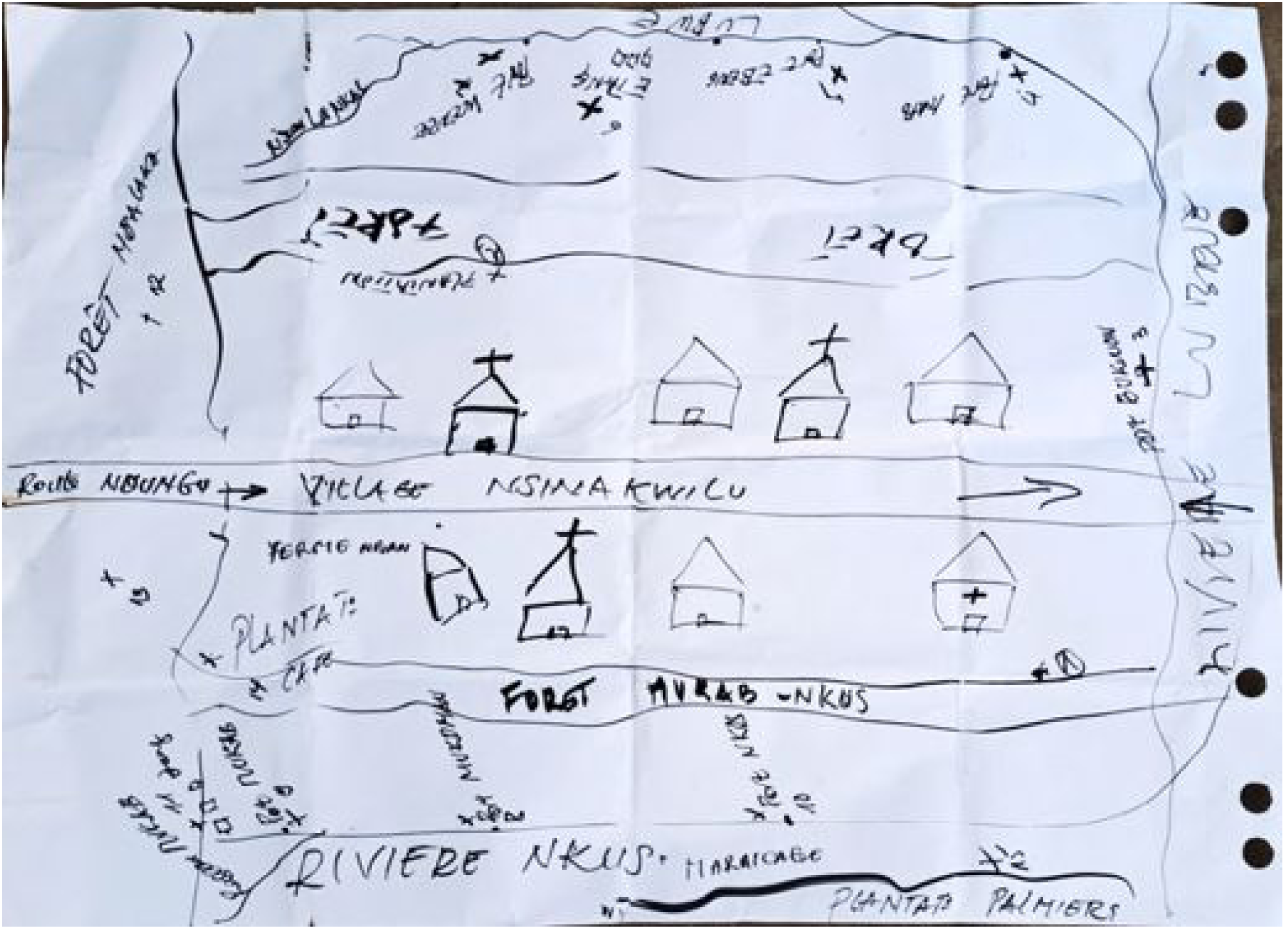
Village map drawn by Nsina Kwilu vector control group members from the community: The map shows the distribution of the agricultural fields, fishponds, forest and small streams around the village.

### 2.5. Tsetse pre-intervention surveys

Baseline entomological surveys were conducted by an expert team in July 2024. Tsetse were collected using pyramidal traps (Gouteux & Lancien, 1986) placed in suitable habitats along the rivers and in identified tsetse-human contact points (agricultural fields, fishponds, and small streams) at about 50 individual locations in total in each village. The trap positions were geo-referenced using a global positioning system receiver (GPS, eTrex 20x, Garmin, Southampton, UK) and visited two days later to collect captured tsetse. The same trap locations were used for tsetse post-intervention monitoring.

### 2.6. Tiny Targets deployments and post-intervention monitoring of tsetse

Since the performance of the insecticide declines after this period (Tirados et al., 2015), Tiny Targets (Vestergaard, Lausanne, Switzerland) were deployed at approximately 6-month intervals. The locations of all targets were recorded using GPSs. Fig.4 shows an example of Tiny Target locations in the Idiofa cluster. For the top-down arm, teams operated from traditional dugout canoes, navigating downstream along the rivers and deploying Tiny Targets on both riverbanks at 50-metre intervals. In the community-based arm, sites were identified with the local vector control group, and teams of three to four experts and community members deployed the targets on foot at the identified human–tsetse contact points (agricultural fields, small streams and fish points, Fig.5).

**Fig. 4.**
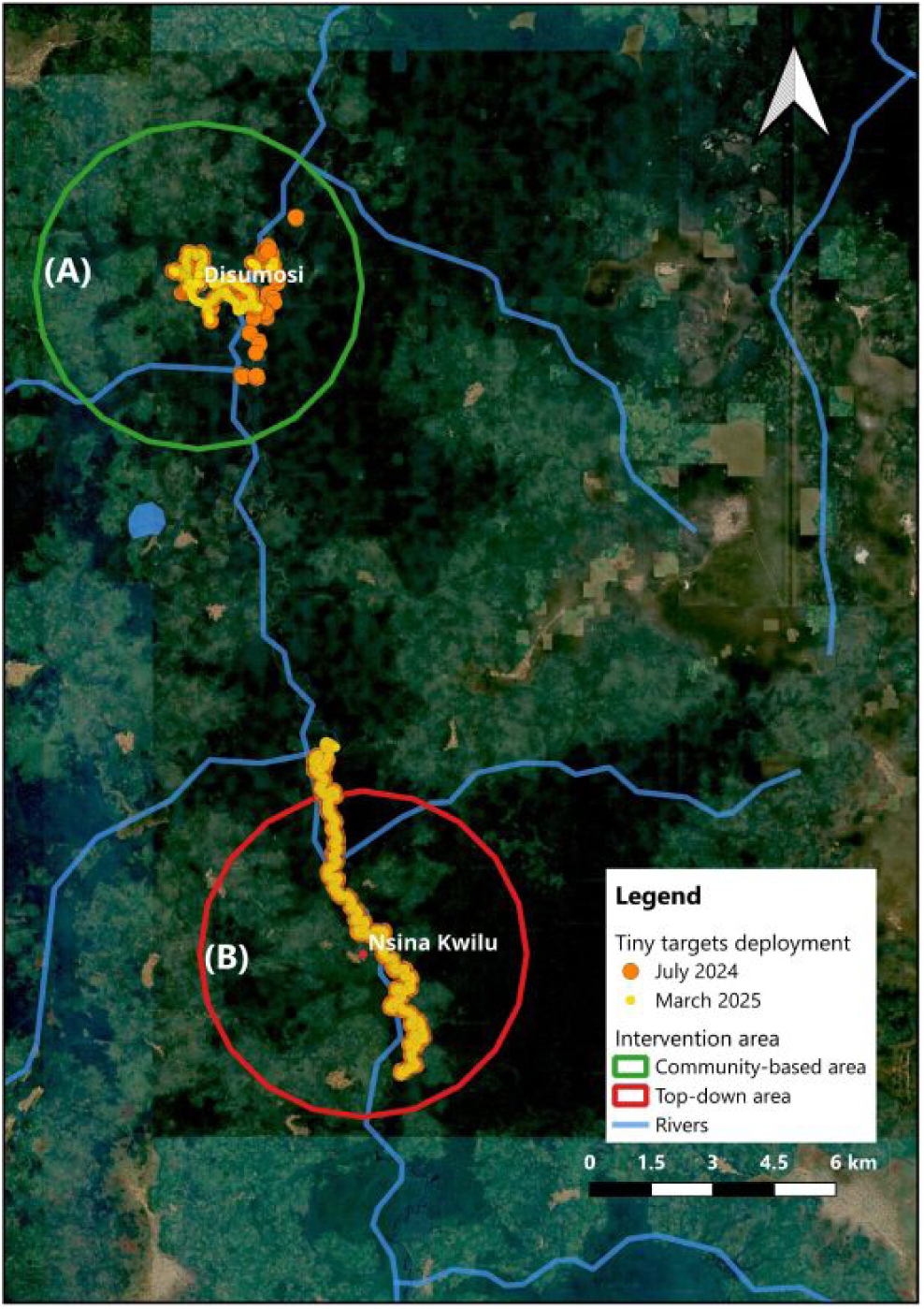
Location and distribution of Tiny Targets in the intervention areas in Idiofa cluster. (A: Tiny Targets deployed by expert teams with local communities at identified contact points; B: Tiny Targets deployed by expert team along the river)

**Fig. 5.**
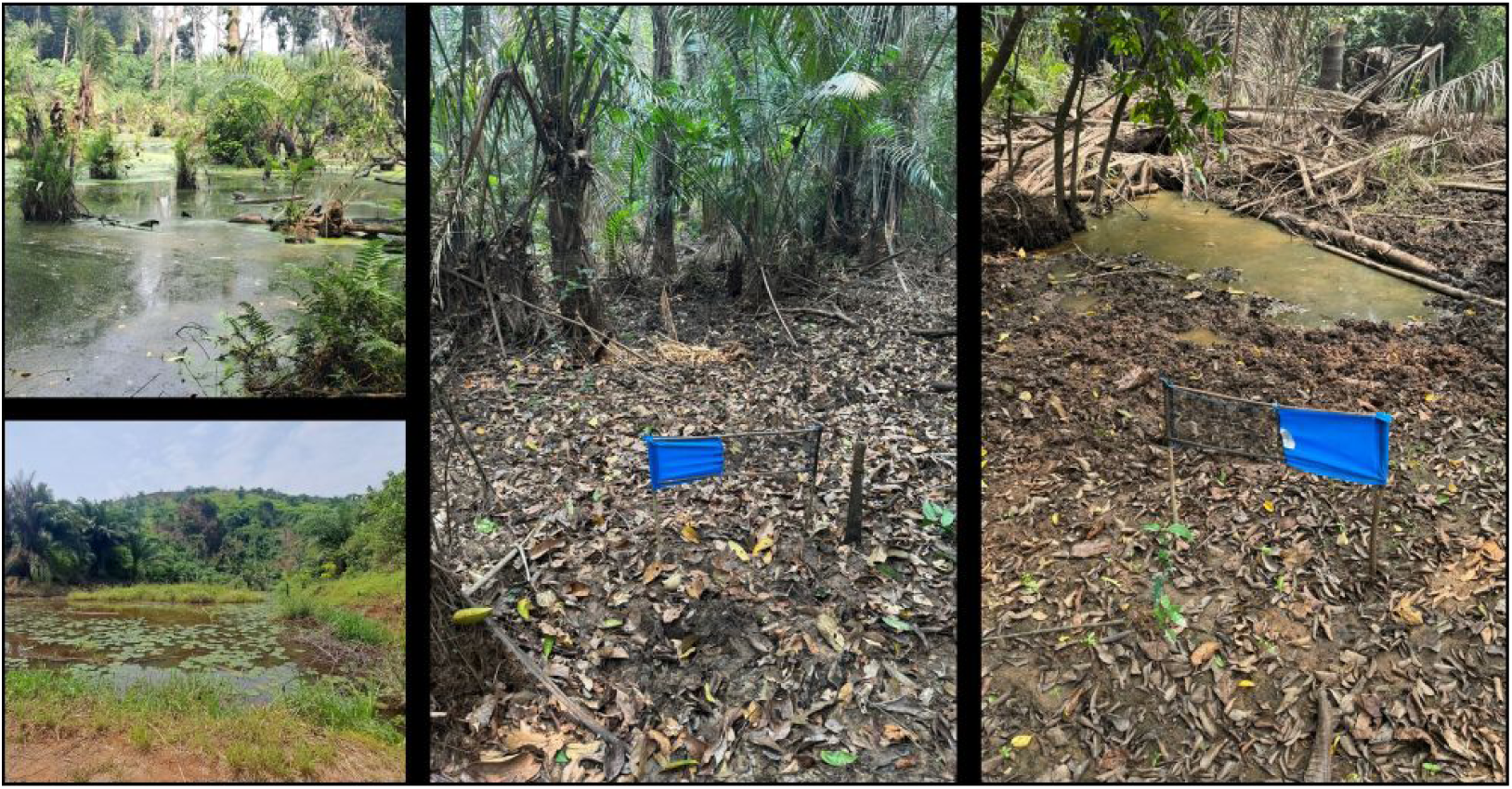
Example of identified human-tsetse contact points and Tiny Targets deployed by the community vector control team.

Entomological monitoring surveys were conducted at the same geo-referenced sentinel positions used for baseline entomological data (both along the riverbank and in the village). These surveys were conducted approximately quarterly following the initial Tiny Targets deployment (see the Supplementary Information S1 for exact trapping times and locations).

### 2.7. Data analysis

We conducted analyses using a generalised linear model (GLM), with the number of tsetse caught for each trap and monitoring period as the response variable and the variables listed in Table 1 as explanatory variables. We assumed the number of tsetse caught follows a negative binomial distribution to account for overdispersion as tsetse catches typically have many traps with no flies alongside a few traps that catch large numbers (Mugenyi et al., 2021). The mean tsetse catch was modelled as a function of the explanatory variables using a log link. Temperature and rainfall data were obtained from the ERA5 data set (Hersbach et al., 2023). Hourly values were averaged over the trapping period and the preceding 10 days, using the ERA5 grid point nearest to each village. Village locations were calculated as the mean latitude and longitude of all traps in that village. The trapping duration (D) was used directly as a model parameter, using the assumption that the mean catch is proportional to D and was included as an offset (log D).

**Table 1.** List of explanatory variables used in the GLMs.

| **Variable** | **Name** | **Description** |
|---|---|---|
| I | Intervention Type | Either 'Community', 'Top-down' or 'No VC'. |
| V | Village | The name of the village where the traps are from. |
| D | Trapping Duration | Number of days the trap is out for. |
| P | Post-T0 | Is either T0 if part of the initial data collection, or 'Post T0' otherwise. |
| M | Monitoring Period | T0, T1, T2 or T3. |
| T | Temperature | Mean temperature in Kelvin at 2m above ground, over the trapping duration and the 10 days beforehand. |
| R | Rainfall | Mean daily rainfall in mm, over the trapping duration and the 10 days beforehand. |

We then fitted 36 different models, each with a different combination of explanatory variables or predictors (Fig. 6). To identify which model best fitted the data, models were compared using the Akaike Information Criterion (AICc) score, which rewards better fits to the data and penalises using additional variables (Burnham & Anderson, 2002). The model with the lowest AICc was selected. To create our 36 models, we considered how different combinations of explanatory variables might explain variation in tsetse catches across interventions and time. Each model included an interaction between a temporal variable (P or M) and a location/intervention variable (I or V) to look at the effect of vector control over time, dependent on the intervention type or village: i.e., P*V, M*V, P*I or M*I. Where P was used in the interaction, M could be added as a main effect, because M contains more information than P (P is equivalent to M with T1, T2 and T3 grouped together). Similarly, where I was used, V could be added, because V contains more information than I (each village was assigned to one intervention). Finally, meteorological variables could be added: rainfall alone, rainfall and temperature as separate terms, or their interaction. All combinations are shown in Fig. 6.

**Fig. 6.**
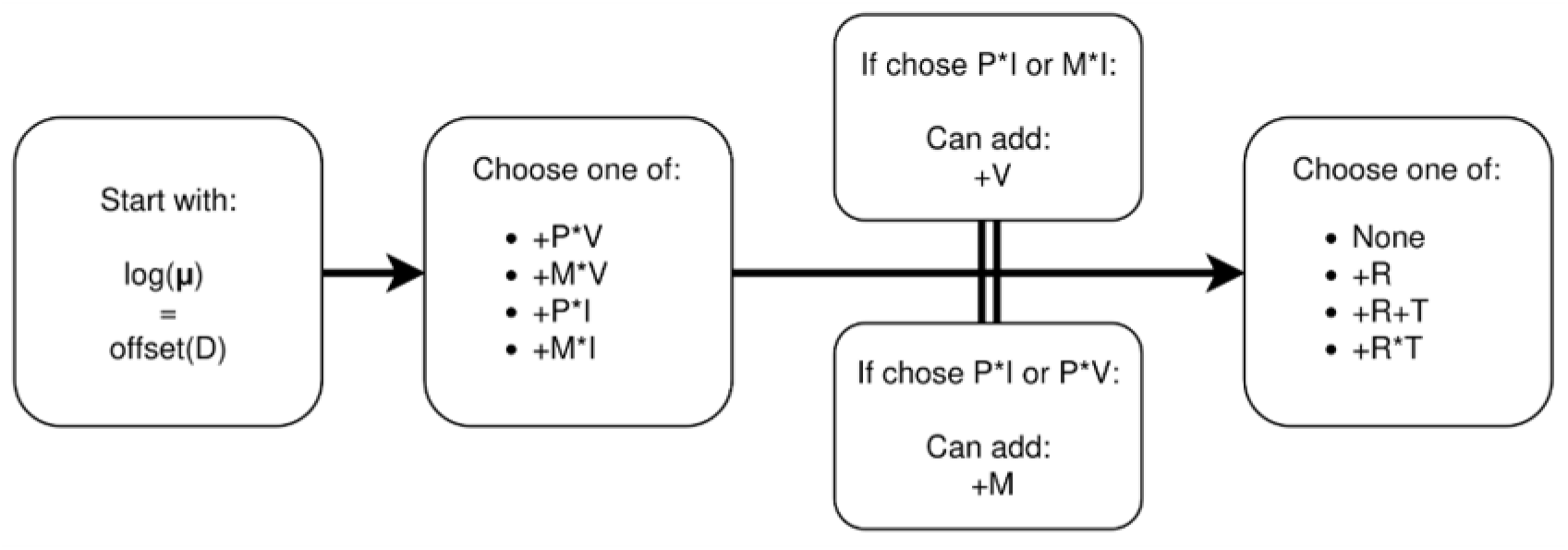
Diagram showing all the different combinations of models we consider – leading to a total of 36 different models. μ is the mean catch, D is the trapping duration in days, P is whether or not it is T0 or post-T0, M is the monitoring period, V is the village, I is the intervention type, T is the temperature, and R is the rainfall.

Models were fitted in R (version 4.6), using the glm.nb function from the MASS package (Venables & Ripley, 2002), and the AICc scores were then calculated using the AICcmodavg package (Mazerolle, 2023). For models with the “+P*I” component, we used the emmeans function of the emmeans package (Lenth & Piaskowski, 2026) to calculate the estimated marginal means, comparing levels of variable P within each level of variable I, i.e. comparing how being at T0 and post-T0 affected the mean tsetse catch, within each intervention type. The contrast function was then used to determine the effect of being post-T0 on the mean catch, using “trt.vs.ctrl” as the method, and “T0” as the reference for variable P. Finally, the summary function was used on the output of the contrast function to obtain the mean and 95% confidence interval (CI) of what we call the “Post-T0 percentage of original tsetse population”, for each intervention type. The code for the necessary data formatting, the GLM fitting in R, and the plotting of results are available at osf.io/9cr4y.

## 3. Results

### 3.1. Pre-intervention entomological survey (T0) and Tiny Target deployments

The baseline entomological survey (T0) and the first deployment of Tiny Targets were carried out from 9^th^ July to 7^th^ August 2024. A total of 318 traps were deployed: 145 in Kenge and 173 in Idiofa, across agricultural fields, fishponds, small streams, and riverbanks. In total, 155 tsetse flies were captured, with mean catches summarised in Table 2. Of these, 59.35% (92) were collected in Idiofa and 40.65% (63) in Kenge. Nsina Kwilu and Kuka Chef were the most infested villages in each cluster, accounting for 71.73% (66/92) and 55.55% (35/63) of the catches, respectively.

**Table 2.** Summary of recorded tsetse catches by intervention for T0. Traps were deployed for either 2 or 3 days.

| **Treatments** | **Number of traps per monitoring event** | **Tsetse Number (% of total)** | **Apparent trap density for T0 (flies/trap/day)** | **95% CI** |
|---|---|---|---|---|
| **Top down** | 96 | 101 (65.16) | 0.53 | 0.428-0.639 |
| **Community-based** | 115 | 42 (27.09) | 0.18 | 0.132-0.247 |
| **Non-intervention** | 107 | 12 (7.75) | 0.050 | 0.029-0.098 |
| **Total** | 318 | 155 | 0.24 | 0.207-0.285 |

Across all 318 trapping sites, the overall apparent density was 0.24 flies/trap/day, 95% CI [0.207, 0.285]. When comparing intervention areas, the apparent density per trap per day was higher in the top-down intervention area (0.53 flies/trap/day, 95% CI [0.428, 0.639]) than in the community-based intervention area (0.18 flies/trap/day, 95% CI [0.132, 0.247]) and the non-intervention area (0.050 flies/trap/day, 95% CI [0.029, 0.098]). Mean tsetse catch distributions are presented in Fig 7.

**Fig. 7.**
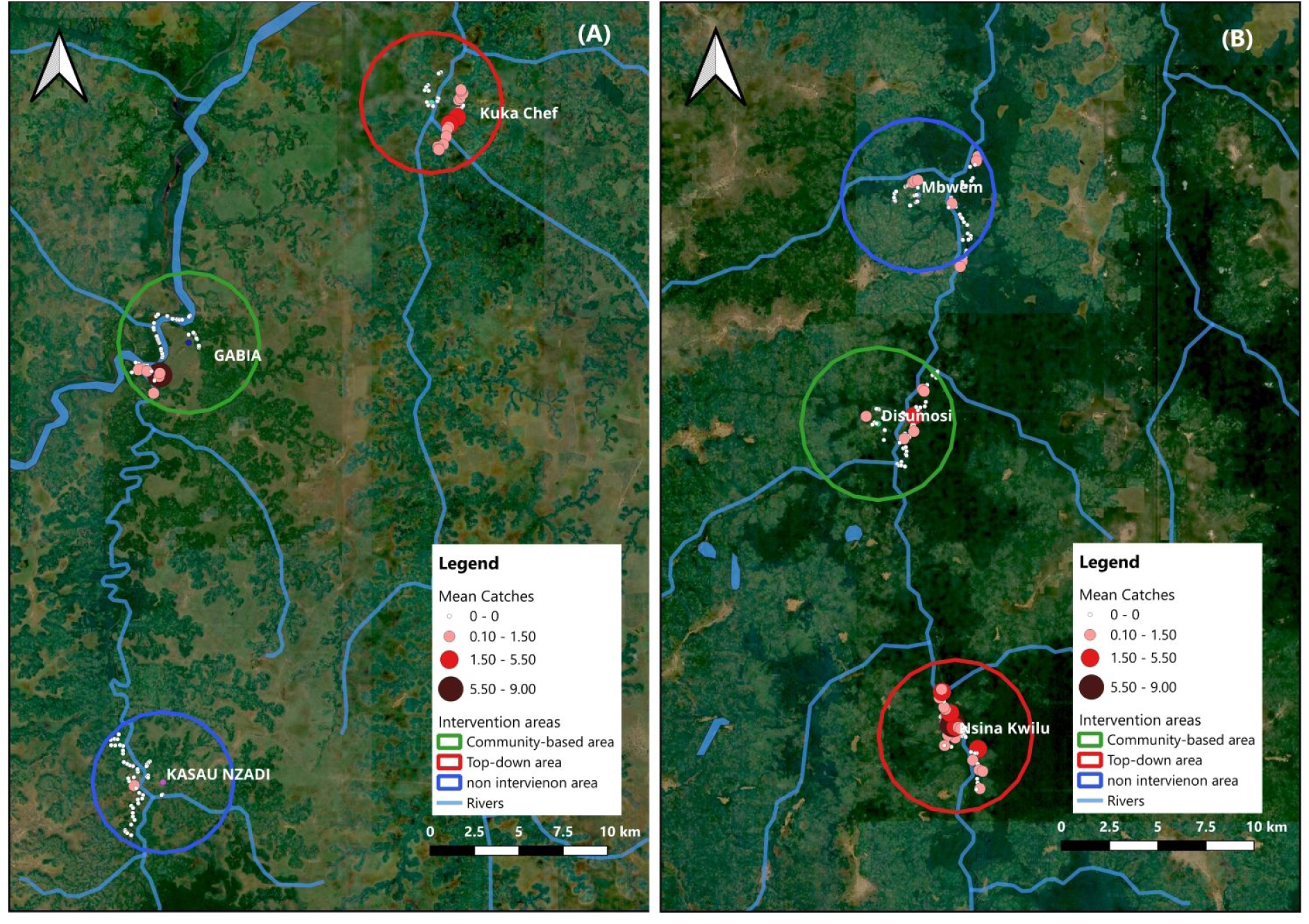
Mean catches during the first entomological survey (T0) in July 2024; (A) cluster Kengue and (B) cluster Idiofa

Notably, the two intervention strategies differed substantially in the number of Tiny Targets deployed. Across the two deployment rounds, 2,132 targets were installed in the top-down intervention arm, compared with 758 in the community-based intervention arm, representing a 64.4% reduction in target use.

### 3.2. Evaluation of the impact of Tiny Targets on tsetse densities

The numbers of tsetse caught in each study arm and monitoring period are shown in Table 3. In all arms, catches decreased between T0 and T1 and between T2 and T3, the two intervals spanning a round of target deployment. Between T1 and T2, catches rose in the top-down and non-intervention arms but continued to fall in the community-based arm.

**Table 3.** Summary of recorded tsetse data by intervention status during entomological monitoring surveys.

| **Treatments** | **Number of traps** | **Tsetse Number<br>Jul 2024 (T0)** | **Tsetse Number<br>Nov 2024 (T1)** | **Tsetse Number<br>Mar 2025 (T2)** | **Tsetse Number<br>Oct 2025 (T3)** |
|---|---|---|---|---|---|
| **Top down** | 96 | 101 | 9 | 17 | 2 |
| **Community-based** | 115 | 42 | 7 | 5 | 2 |
| **Non-intervention** | 107 | 12 | 6 | 10 | 7 |

Model 9 had the lowest AICc and was therefore selected as the best-fitting model: log(μ) = offset(D) + P * I + M + V, where μ is the expected tsetse catch per trap per monitoring period. This model did not include the rainfall or temperature data. Instead, it looked at the effects of the monitoring period (M), the village (V), and the interaction between intervention type (I)and the pre/post-intervention period (P).

Including temperature and rainfall did not improve model fit. It increased the AICc score and often widened the confidence intervals of the estimates, adding uncertainty to results. This can be seen in Table 4, with the differences between Models 9, 18, 27 and 36, where the only differences between them are meteorological variables. The AICc scores of all the models we considered are shown in the Supplementary Information S2 and S3, and Table 4 shows the three best models, the worst model, and the minimal and maximal models, and their AICc scores.

**Table 4.** Key GLM models considered for the logarithm of the mean tsetse catch, along with their AICc scores. Model 1 is one of the minimal models, having the fewest variables, whereas Model 36 is the maximal model. Models 9, 18 and 27 are the models with the top 3 AICc scores, and Model 29 has the highest (worst) AICc score. A full list of models and their AICc scores is found in the Supplementary Information S2.

| **Number** | **Model** | **AICc** | **Description** |
|---|---|---|---|
| 1 | log(µ) = offset(D) + P * I | 957.7 | Minimal |
| 9 | log(µ) = offset(D) + P * I + M + V | 945.1 | Best |
| 18 | log(µ) = offset(D) + P * I + M + V + R | 947.0 | Second best |
| 27 | log(µ) = offset(D) + P * I + M + V + R + T | 947.4 | Third best |
| 29 | log(µ) = offset(D) + M * I + R * T | 959.3 | Worst |
| 36 | log(µ) = offset(D) + P * I + M + V + R * T | 949.4 | Maximal |

Figure 8 shows the apparent trap density during and after T0, together with the results of our best-scoring (Model 9) GLM fits. Results indicate that, for the no-VC treatment, a value of 100% (equivalent to no reduction in tsetse abundance) falls well within the 95% CI, suggesting that there is insufficient evidence to conclude that the no-intervention arm resulted in a reduction in the tsetse population, as expected. Meanwhile, both community-based and top-down interventions resulted in significant reductions to the tsetse population, with the 95% CIs on the post-T0 percentage of the original tsetse population for each of these falling well below the value of 100%. In particular, the top-down intervention provided a mean reduction of 92.2% (95% CI: 84.7, 96.0), and community-based provided a mean reduction of 89.5% (95% CI: 77.2, 95.1), only slightly less than we obtained for top-down. A similar analysis was conducted for models which instead look at the effect of vector control in each village or look at how including rainfall and temperature data can change our results (see Supplementary Information S3).

**Fig. 8.**
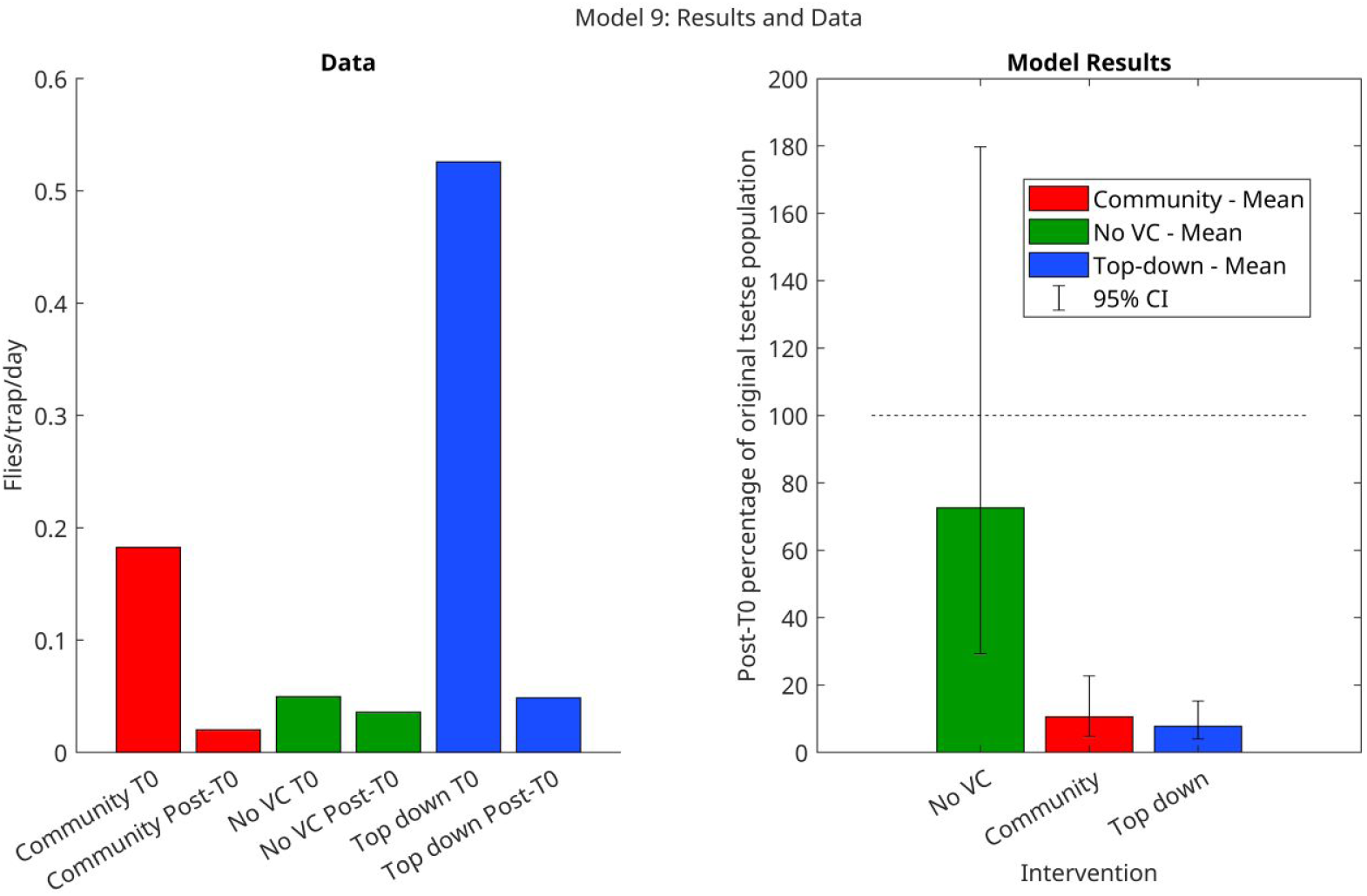
The apparent trap density (flies/trap/day) at T0 and post-T0, for each intervention type (left). Post-vector control (VC) percentage of original tsetse population, as a result of each intervention type with 95% confidence intervals (CIs) computed using the best-fitting generalised linear model (Model 9) (right).

## Discussion

The DRC accounts for the majority of remaining gHAT cases globally. As case numbers fall, sustaining national-scale top-down expert-led vector control may become financially and logistically unfeasible, particularly in remote environments where access is limited. In this context, integrating community-based vector control into national strategies represents an option to mitigate the challenge. This study provides the first evidence from the DRC that community-based deployment of Tiny Targets can significantly reduce tsetse densities. While previous studies have demonstrated the impact of large-scale, expert-led deployment in multiple endemic countries (Courtin et al., 2015; Mahamat et al., 2017; Tirados et al., 2020), studies of community-based vector control have focused on the feasibility of community participation and have primarily examined community perceptions, acceptability, and engagement (Kovacic et al., 2015; Vander Kelen et al., 2020) rather than the entomological impact on tsetse densities.

Our findings showed that although expert-led strategies achieved the fastest reduction in tsetse populations, community-based deployment produced comparable and sustained effects, supporting its use as a viable and scalable approach for vector control, particularly in remote settings. Importantly, the two strategies differed in where targets were deployed. Expert-led deployment primarily targeted the banks of major rivers accessible by canoe (Tirados et al., 2015), whereas community members used their local knowledge to deploy targets in agricultural fields, along smaller streams, around fishponds, and in other locations where they frequently encountered tsetse (Vander Kelen et al., 2020). The two approaches therefore targeted different components of the local landscape. Despite these spatial differences, both approaches could potentially suppress the same interconnected tsetse population. Tsetse are particularly susceptible to interventions that increase adult mortality because of their low reproductive rate (Hargrove, 1988). Modelling and field studies indicate that imposing relatively modest additional mortality on adult females can substantially suppress tsetse populations, with sustained daily mortality of approximately 4% potentially eliminating isolated populations and producing substantial reductions even where populations are subject to immigration (Tirados et al., 2015; Vale et al., 2015). Thus, if tsetse encountered along major rivers and those surrounding fields, smaller waterways, and other community-used environments form part of an interconnected population, effective suppression may depend less on deploying targets in one particular habitat than on imposing sufficient mortality across the population. The comparable reductions observed under the two deployment strategies are consistent with this hypothesis. Community-led deployment did not reproduce the spatial pattern of conventional expert-led operations, but it nevertheless achieved sustained tsetse suppression. This suggests that local knowledge may enable communities to identify alternative sites where Tiny Targets can intercept enough tsetse to affect the wider population. Community-led and expert-led deployment may therefore be complementary with expert teams targeting major river systems, while communities can extend vector control into smaller waterways, agricultural areas, and other sites of human-tsetse contact that are difficult for centralised teams to access. Further studies examining tsetse movement and population connectivity between these environments would be valuable for testing this mechanism.

The rapid suppression observed in both intervention arms during the first post-intervention follow-up aligns with previous studies demonstrating the high efficacy of Tiny Targets in reducing tsetse populations (Rayaisse et al., 2020b; Tirados et al., 2020; Kaba et al., 2021; Tresor et al., 2023). Despite initial baseline density differences across arms, the magnitude of reduction remained consistently high, and suppression was maintained for the full 15-month period. Notably, the use of the GLM and the data from the non-intervention arm allowed us to factor in the effects of possible seasonal and environmental fluctuations into the calculation of the reduction in tsetse population. Following Tiny Targets deployment, our study showed that the “top-down” expert-led deployment produced the most rapid reductions in tsetse density. Three months after the first deployment (T1), the apparent density per trap per day had fallen by more than 90% in the intervention area, confirming the effectiveness of expert teams operating along riverine habitats. This observation is consistent with studies in Uganda, Guinea, Cameroon and previous DRC interventions (Shaw et al., 2015; Courtin et al., 2015; Mahamat et al., 2017; Ndung’u et al., 2020; Tirados et al., 2020; Tresor et al., 2023). The steep decline likely reflects the systematic and spatially continuous treatment of major tsetse breeding and resting sites along rivers, a core habitat for *Glossina* in this ecological context.

Consistent with results from Uganda and DRC, our study confirms the operational feasibility and community engagement of decentralised deployment (Kovacic et al., 2015; Vander Kelen et al., 2020). Community-based deployment also generated significant reductions in observed tsetse density (up to 95% at T3), supporting the hypothesis that locally trained teams can achieve meaningful entomological impact. Although the initial observed reduction was slightly lower compared with the top-down approach (83% vs 91%), the long-term suppression observed at T3 was comparable. Additionally, the 95% CIs on the fitted reduction in tsetse overlap for the two interventions, meaning there is not sufficient evidence to suggest top-down interventions are more effective than community-based interventions. We note that the different intervention arms have different T0 catch amounts, which partially explains why the levels of uncertainty on the reduction in tsetse differ. This demonstrates that communities can successfully identify local micro-habitats, which are often beyond the reach of expert-led riverine deployment. Beyond effectiveness, this approach offers several operational advantages. Community teams can maintain Tiny Targets at local contact sites with minimal external support, reducing the need for fuel, riverboats, and specialised personnel, and thus lowering programme costs. By naturally focusing on the areas where they live and work, communities can extend coverage to smaller-scale habitats that may be overlooked by centralised teams. Moreover, the participatory nature of community engagement fosters local ownership, strengthens behaviour change, and promotes sustained involvement in vector control activities (Okoth et al., 1991; Kovacic et al., 2013; Kelen et al., 2023). Together, these benefits align with WHO recommendations for adaptive, context-specific strategies in low-incidence settings and position community-based interventions as a promising option for maintaining tsetse suppression in the post-elimination eras (WHO, 2020).

An important finding of this study was that community-based deployment achieved substantial tsetse suppression using considerably fewer Tiny Targets than the conventional top-down approach. Across the two deployment rounds, 758 targets were deployed in community-based intervention areas compared with 2,132 in top-down areas, representing a 64.4% reduction in the number of targets used. Despite this difference, both interventions result in significant reductions in tsetse density. This finding suggests that targeting locations identified through community knowledge may offer opportunities to reduce the number of targets required to achieve substantial vector suppression. Such an approach could reduce expenditure on target numbers, transportation and deployment activities, potentially improving the operational efficiency and affordability of vector control in resource-constrained settings.

This study has several limitations that should be considered when interpreting the findings. First, the study was conducted in only two clusters comprising six villages. Although site selection was systematic, the limited number of study sites restricts the generalisability of the findings across the highly heterogeneous geographical, ecological, and demographic settings of the DRC. Similar patterns may be expected in gHAT hotspots with characteristics comparable to those of the study sites, but further studies across a broader range of settings are needed to determine the wider applicability of these findings. The villages selected were relatively “self-contained” villages, whereas gHAT may also be found in clusters of villages or hamlets or in larger towns. Second, differences in baseline tsetse densities between study areas may have influenced the observed intervention effects. In addition, evaluating the long-term durability of community participation, the minimum target density needed to sustain suppression, and integration with screening and treatment activities will also be essential.

Despite these limitations, the study provides strong evidence that community-based Tiny Targets deployment can complement and, in some contexts, perhaps substitute expert-led strategies. A key challenge will be developing criteria to select when and where to implement community activities. As NSSCPs move toward the 2030 elimination target, decentralising vector control may provide a practical means of consolidating gains, especially in remote or resource-limited settings. Integrating community-led approaches into national vector control structures could enable more continuous suppression of tsetse populations at relatively low cost. Modelling and cost-effectiveness analyses are already providing recommendations for guiding medical and top-down vector interventions against gHAT in DRC (Antillon et al., 2026). Future analyses could help guide where community-based interventions are most needed and are an efficient use of resources; the present study is the first to provide quantitative data to parameterise tsetse reductions and the consequent impact on disease burden in such modelling.

The future role of vector control within gHAT elimination programmes will depend on several factors, including the outcomes of ongoing research into new diagnostic and treatment strategies, such as screen-and-treat approaches involving acoziborole (Nicco et al., 2025), as well as the availability of financial and operational resources (Barrett et al., 2024).

## 4. Conclusion

This field study demonstrates that community-based deployment of Tiny Targets can achieve substantial and sustained reductions in tsetse densities, supporting its potential as a complementary approach to expert-led vector control. Although expert-led deployment produced a more rapid initial reduction in tsetse density, both implementation strategies achieved substantial suppression over the evaluation period. These findings indicate that Tiny Targets can remain effective when deployed through different operational models and support further consideration of community-based approaches for extending and sustaining vector control in remote and difficult-to-access settings. The results of this study may be particularly relevant under several potential future strategies: extending vector control to areas beyond the operational reach of expert-led programmes; integrating targeted vector control with screen-and-treat strategies; and implementing reactive vector control in response to detected cases or evidence of residual transmission. In these contexts, community-based deployment could provide a flexible mechanism for rapidly implementing or maintaining localised tsetse suppression while reducing reliance on centrally organised deployment teams. Integrating community-led and expert-led approaches according to local epidemiological and operational conditions may therefore contribute to a more adaptable and sustainable vector control strategy as the DRC progresses towards interruption of gHAT transmission.

## Declarations

**Consent to publish declaration:** Not applicable

**Availability of data and materials:** All data generated or analysed during this study are included within the article and its additional files.

**Competing interests:** The authors declare that they have no conflicts of interest.

**Funding:** This work was supported by the Gates Foundation through the TrypElim grant (INV-030014) to AH and HAT MEPP project (INV-061233) to KSR. RS was supported by the Engineering and Physical Sciences Research Council through the MathSys CDT (grant number EP/S022244/1). ELD was supported by the Royal Society (grant number URF\R1\241605).

**Author contributions:** CB and IT designed the study. CB, RB, FM, PRB, IT, CVK performed the research. CB, RS, ELD, KSR analysed and interpreted the data. CB, RS wrote the manuscript. IT, AH, SD, KSR supervised the study. All authors contributed to manuscript revision and approved the final version.

## Acknowledgements

We thank the PNLTHA (programme National de Lutte contre la Trypanosomiase Africaine) for facilitating logistics and access to the field. We also sincerely thank the Kenge and Idiofa communities for their warm welcome and engagement during the study.

## AI use statement

During the writing of this work, the authors used Grammarly software to help with checking of spelling, punctuation, and grammar. AI tools were not used to come up with ideas, perform the analysis, draft text, or add citations. All edits proposed by Grammarly were reviewed by the authors, who claim full responsibility for the text.

## Rights retention statement

A Creative Commons Attribution 4.0 License has already been assigned to the Author Accepted Manuscript version that might arise from this submission

## References

Antillon, M., Huang, C., & Sutherland, S. A. (2026). Cost-effectiveness of end-game strategies against sleeping sickness across the Democratic Republic of Congo. 1–23. 10.1371/journal.pntd.0014777

Barrett MP, Priotto G, Franco JR, Lejon V, L. A. (2024). Elimination of human African trypanosomiasis: The long last mile. 4–9. 10.1371/journal.pntd.0012091

Bessell, P. R., Esterhuizen, J., Lehane, M. J., Longbottom, J., Mugenyi, A., Selby, R., Tirados, I., Torr, S. J., Waiswa, C., Wamboga, C., & Hope, A. (2021). Estimating the impact of Tiny Targets in reducing the incidence of Gambian sleeping sickness in the North-west Uganda focus. Parasites and Vectors, 14(1), 1–13. 10.1186/s13071-021-04889-x

Büscher, P., Cecchi, G., Jamonneau, V., & Priotto, G. (2017). Human African trypanosomiasis. The Lancet, 390(10110), 2397–2409. 10.1016/S0140-6736(17)31510-6

Checchi, F., Karunakara, U., & Priotto, G. (2011). Accuracy of Five Algorithms to Diagnose Gambiense Human African Trypanosomiasis. 5(7). 10.1371/journal.pntd.0001233

Courtin, F., Camara, M., Rayaisse, J. B., Kagbadouno, M., Dama, E., Camara, O., Traoré, I. S., Rouamba, J., Peylhard, M., Somda, M. B., Leno, M., Lehane, M. J., Torr, S. J., Solano, P., Jamonneau, V., & Bucheton, B. (2015). Reducing human-tsetse contact significantly enhances the efficacy of sleeping sickness active screening campaigns: A promising result in the context of elimination. PLoS Neglected Tropical Diseases, 9(8), 1–12. 10.1371/journal.pntd.0003727

Courtin, F., Kaba, D., Rayaisse, J., Id, P. S., Torr, S. J., & Id, A. P. M. S. (2022). The cost of tsetse control using ‘ Tiny Targets’ in the sleeping sickness endemic forest area ^te d’ Ivoire: Implications for of Bonon in Co comparing costs across different settings. 1–22. 10.1371/journal.pntd.0010033

Etshumba, J. M., Bebe, D. N., Emina, J., & Ndosimao, C. N. (2024). Profiles of Community Care Sites and provider Community Health Workers: A Case study at Gombe Matadi, Kenge and Kisantu Rural Health Zones in the Democratic Republic of Congo. Global Journal of Health Science, 16(4), 62. 10.5539/gjhs.v16n4p62

Fairlamb, A. H., & Bowman, I. B. R. (1977). Trypanosoma brucei: Suramin and other trypanocidal compounds’ effects on sn-glycerol-3-phosphate oxidase. Experimental Parasitology, 43(2), 353–361. 10.1016/0014-4894(77)90040-6

Franco, ose R., Priotto, G., Paone, M., Cecchi, G., Ebeja, K., Simarro, P. P., Sankara, D., Metwally, S. B. A., & Argaw, D. (2024). The elimination of human African trypanosomiasis: Monitoring progress towards the 2021 – 2030 WHO road map targets. PLoS Neglected Tropical Diseases, 1–22. 10.1371/journal.pntd.0012111

Franco, J. R., Cecchi, G., Priotto, G., Paone, M., Diarra, A., Grout, L., Simarro, P. P., Zhao, W., & Argaw, D. (2018). Monitoring the elimination of human African trypanosomiasis: Update to 2016. PLoS Neglected Tropical Diseases, 12(12), 1–16. 10.1371/journal.pntd.0006890

Gouteux, P., & Lancien, J. (1986). Le piege pyramidal a tsé-tsé (Diptera: Glossinidae) pour la capture et la lutte Essais comparatifs et description de nouveaux systèmes de capture. Tropical Medicine and Parasitology, 37(1986), 61–66.

Hargrove, J. W. (1988). Tsetse: the limits to population growth. Medical and Veterinary Entomology, 2(3), 203–217. 10.1111/J.1365-2915.1988.TB00184.X;WGROUP:STRING:PUBLICATION

Headrick, D. R. (2014). Sleeping Sickness Epidemics and Colonial Responses in East and Central Africa, 1900-1940. PLoS Neglected Tropical Diseases, 8(4). 10.1371/journal.pntd.0002772

Holmes, P. (2014). First WHO Meeting of Stakeholders on Elimination of Gambiense Human African Trypanosomiasis. PLoS Neglected Tropical Diseases, 8(10), 1–2. 10.1371/journal.pntd.0003244

Huang, C., Crump, R. E., Brown, P. E., Spencer, S. E. F., Miaka, E. M., Shampa, C., Keeling, M. J., & Rock, K. S. (2022). gambiense sleeping sickness in the Democratic Republic of Congo. Nature Communications, 13(1448), 1–11. 10.1038/s41467-022-29192-w

Kaba, D., Djohan, V., Berté, D., Ta, B. T. D., Selby, R., Kouadio, K. A. D. M., Coulibaly, B., Traoré, G., Rayaisse, J. B., Fauret, P., Jamonneau, V., Lingue, K., Solano, P., Torr, S. J., & Courtin, F. (2021). Use of vector control to protect people from sleeping sickness in the focus of bonon (Côte d’ivoire). PLoS Neglected Tropical Diseases, 15(6). 10.1371/journal.pntd.0009404

Kelen, C. Vander, Mpanya, A., Boelaert, M., Miaka, E., Chacón, D. P., Pulford, J., Selby, R., & Torr, S. J. (2020). Feasibility of community-based control of tsetse: A pilot project using tiny targets in the democratic republic of congo. PLoS Neglected Tropical Diseases, 14(9), 1–19. 10.1371/journal.pntd.0008696

Kelen, C. Vander, Mpanya, A., Hasker, E., Miaka, E., Nzuzi, R., Pulford, J., Torr, S., & Chacon, D. P. (2023). Community empowerment through participation in a tsetse control project in the Democratic Republic of Congo. PLOS Global Public Health, 3(6), 1–16. 10.1371/journal.pgph.0001325

Kennedy, P. G. E. (2013). Clinical features, diagnosis, and treatment of human African trypanosomiasis (sleeping sickness). The Lancet Neurology, 12(2), 186–194. 10.1016/S1474-4422(12)70296-X

Kennedy, P. G. E. (2019). Update on human African trypanosomiasis (sleeping sickness). Journal of Neurology, 0123456789, 1–4. 10.1007/s00415-019-09425-7

Kovacic, V., Tirados, I., Esterhuizen, J., Mangwiro, C. T. N., Torr, S. J., Lehane, M. J., & Smith, H. (2013). Community Acceptance of Tsetse Control Baits: A Qualitative Study in Arua District, North West Uganda. PLoS Neglected Tropical Diseases, 7(12). 10.1371/journal.pntd.0002579

Lumbala, C., Biéler, S., Kayembe, S., Makabuza, J., Ongarello, S., & Ndung’u, J. M. (2018). Prospective evaluation of a rapid diagnostic test for Trypanosoma brucei gambiense infection developed using recombinant antigens. PLoS Neglected Tropical Diseases, 12(3), 1–20. 10.1371/journal.pntd.0006386

Mahamat, M. H., Peka, M., Rayaisse, J. B., Rock, K. S., Toko, M. A., Darnas, J., Brahim, G. M., Alkatib, A. B., Yoni, W., Tirados, I., Courtin, F., Brand, S. P. C., Nersy, C., Alfaroukh, I. O., Torr, S. J., Lehane, M. J., & Solano, P. (2017). Adding tsetse control to medical activities contributes to decreasing transmission of sleeping sickness in the Mandoul focus (Chad). PLoS Neglected Tropical Diseases, 11(7), 1–16. 10.1371/journal.pntd.0005792

Ndung’u, J. M., Mugenyi, A., Mortensen, A., Hope, A., Mollo, B. G., Id, B. B., Wamboga, C., Id, C. W., Kaba, D., Matovu, E., Rayaisse, B., Id, J. B., Lingley, J., & Esterhuizen, J. (2020). Trypa-NO ! contributes to the elimination of gambiense human African trypanosomiasis by combining tsetse control with “ screen, diagnose and treat” using innovative tools and strategies. PLoS Neglected Tropical Diseases, 1–9. 10.1371/journal.pntd.0008738

Nicco, E., Lejon, V., Miaka, E. M., Mumba, D., Mpanya, A., Kambo, C., Ngolo, D., Mutombo, W., Hugonnet, S., Rembry, S., Tipple, C., Inocencio, R., Luz, D., Snijders, R., Kelen, C. Vander, Rogé, S., Van Reet, N., Tarral, A., Verlé, P., & Hasker, E. (2025). The STROGHAT study protocol: An intervention study to evaluate safety, effectiveness and feasibility of treating gambiense HAT seropositive subjects with acoziborole. Open Research Europe, 23, 1–22.

Okoth, J. O., Kirumira, E. K., & Kapaata, R. (1991). A new approach to community participation in tsetse control in the Busoga sleeping sickness focus, Uganda. A preliminary report. Annals of Tropical Medicine and Parasitology, 85(3), 315–322. 10.1080/00034983.1991.11812567

Ortu, G., & Williams, O. (2017). Neglected tropical diseases: Exploring long term practical approaches to achieve sustainable disease elimination and beyond. Infectious Diseases of Poverty, 6(1), 1– 12. 10.1186/s40249-017-0361-8

Rayaisse, J. B., Courtin, F., Mahamat, M. H., Chérif, M., Yoni, W., Gadjibet, N. M. O., Peka, M., Solano, P., Torr, S. J., & Shaw, A. P. M. (2020a). Delivering ‘ tiny targets’ in a remote region of southern Chad: a cost analysis of tsetse control in the Mandoul sleeping sickness focus. Parasites & Vectors, 1–16. 10.1186/s13071-020-04286-w

Rayaisse, J. B., Courtin, F., Mahamat, M. H., Chérif, M., Yoni, W., Gadjibet, N. M. O., Peka, M., Solano, P., Torr, S. J., & Shaw, A. P. M. (2020b). Delivering ‘ tiny targets’ in a remote region of southern Chad: a cost analysis of tsetse control in the Mandoul sleeping sickness focus. Parasites & Vectors, 1–16. 10.1186/s13071-020-04286-w

Rock, K. S., Torr, S. J., Lumbala, C., & Keeling, M. J. (2015). Quantitative evaluation of the strategy to eliminate human African trypanosomiasis in the Democratic Republic of Congo. Parasites and Vectors, 8(1), 1–13. 10.1186/s13071-015-1131-8

Rock, K. S., Torr, S. J., Lumbala, C., & Keeling, M. J. (2017). Predicting the Impact of Intervention Strategies for Sleeping Sickness in Two High-Endemicity Health Zones of the Democratic Republic of Congo. PLoS Neglected Tropical Diseases, 11(1), 1–17. 10.1371/journal.pntd.0005162

Shaw, A. P.M., Torr, S. J., Waiswa, C., Cecchi, G., Wint, G. R. W., Mattioli, R. C., & Robinson, T. P. (2013). Estimating the costs of tsetse control options: An example for Uganda. Preventive Veterinary Medicine, 110(3–4), 290–303. 10.1016/j.prevetmed.2012.12.014

Shaw, Alexandra P.M., Tirados, I., Mangwiro, C. T. N., Esterhuizen, J., Lehane, M. J., Torr, S. J., & Kovacic, V. (2015). Costs Of Using “Tiny Targets” to Control Glossina fuscipes fuscipes, a Vector of Gambiense Sleeping Sickness in Arua District of Uganda. PLoS Neglected Tropical Diseases, 9(3), 1–19. 10.1371/journal.pntd.0003624

Simarro, P. P., Diarra, A., Postigo, J. A. R., Franco, J. R., & Jannin, J. G. (2011). The human african trypanosomiasis control and surveillance programme of the world health organization 2000-2009: The way forward. PLoS Neglected Tropical Diseases, 5(2). 10.1371/journal.pntd.0001007

Snijders, R., Fukinsia, A., Nganzobo, P., Miaka, E., Hasker, E., Mpanya, A., & An, M. (2026). The Household Burden of Sleeping Sickness: Out-of-Pocket Costs for Diagnosis and Treatment. 1– 20.

Solano, P., Torr, S. J., & Lehane, M. J. (2013). Is vector control needed to eliminate gambiense human African trypanosomiasis? 3(July), 2011–2013. 10.3389/fcimb.2013.00033

Stone, C. M., & Chitnis, N. (2015). Implications of Heterogeneous Biting Exposure and Animal Hosts on Trypanosomiasis brucei gambiense Transmission and Control. PLoS Computational Biology, 11(10), 1–22. 10.1371/journal.pcbi.1004514

Tirados, I., Esterhuizen, J., Kovacic, V., Mangwiro, T. N. C., Vale, G. A., Hastings, I., Solano, P., Lehane, M. J., & Torr, S. J. (2015). Tsetse control and Gambian sleeping sickness; implications for control strategy. PLoS Neglected Tropical Diseases, 9(8), 1–22. 10.1371/journal.pntd.0003822

Tirados, I., Hope, A., Selby, R., Mpembele, F., Miaka, E. M., Boelaert, M., Lehane, M. J., Torr, S. J., & Stanton, M. C. (2020). Impact of tiny targets on glossina fuscipes quanzensis, the primary vector of human african trypanosomiasis in the democratic Republic of the Congo. PLoS Neglected Tropical Diseases, 14(10), 1–20. 10.1371/journal.pntd.0008270

Tresor, T., Tanekou, M., Ursain, C., Tsakeng, B., Tirados, I., Acho, A., Bigoga, J., Wondji, C. S., & Njiokou, F. (2023). Impact of a small-scale tsetse fly control operation with deltamethrin impregnated “Tiny Targets” on tsetse density and trypanosomes’ circulation in the Campo sleeping sickness focus of South Cameroon. PLoS Neglected Tropical Diseases, 1–14. 10.1371/journal.pntd.0011802

Vale, G. A., Hargrove, J. W., Lehane, M. J., Solano, P., & Torr, S. J. (2015). Optimal Strategies for Controlling Riverine Tsetse Flies Using Targets: A Modelling Study. 1–21. 10.1371/journal.pntd.0003615

WHO. (1998). Control and surveillance of African trypanosomiasis.

World Health Organization. (2020). Ending the neglect to attain the sustainable development goals: a road map for neglected tropical diseases 2021–2030.

WHO. Global Health Observatory data repository—Human African Trypanosomiasis. https://www.who.int/data/gho/data/indicators/indicator-details/GHO/hat-tb-gambiense

World Gazetteer. 2012. “Bandundu: Largest Cities and Towns and Statistics of their Population”. https://archive.ph/l7oz.

